# Basic color categories structure color memory around their focal colors

**DOI:** 10.64898/2026.12.05.771553

**Authors:** Takuma Morimoto, Hideki Maruyama, Tohru Sugiyama, Keiji Uchikawa

## Abstract

In everyday life, colors often need to be compared from memory—for example, when choosing an item to match something left at home. If memory simply blurred a color, remembered colors should scatter around it without a systematic direction in color space. We asked whether color memory is instead structured by basic color categories, each centered on a focal color—the best or most typical example of that category. Observers remembered an OSA Uniform Color Scales chip for 30 s and reproduced it using three tasks: sorting 424 chips down to one, adjusting a CRT color, or accepting or rejecting presented colors. They also named colors using the 11 basic color terms. In all three tasks, remembered colors remained within the original category more often than predicted by a null model matched for overall uncertainty, although with three colors in memory this held reliably for only one of two observers. Colors near category boundaries were remembered within one category or the other, rather than between them. Memories also tended to shift toward the focal color of their category. They became more saturated when chosen among the chips, but not when adjusted on the CRT. Thus, color memory appears to be organized by categories: remembered colors tend to remain within their category and shift toward its focal color.

## 1. Introduction

Colors often need to be compared from memory. Matching paint to a wall, or judging whether a fruit has ripened since yesterday, requires comparing a color that is present with one that is remembered. Such comparisons also underlie color constancy across time (Jin & Shevell, 1996; Uchikawa, Kuriki, & Tone, 1998; Ling & Hurlbert, 2008) and the memory colors of familiar objects (Hering, 1920/1964; Bartleson, 1960; Hansen, Olkkonen, Walter, & Gegenfurtner, 2006; Olkkonen, Hansen, & Gegenfurtner, 2008; Witzel, Valkova, Hansen, & Gegenfurtner, 2011; Hasantash, Lafer-Sousa, Afraz, & Conway, 2019). Understanding what color information is retained in memory and how it changes over time is therefore fundamental to understanding color perception.

The classical view is that memory “blurs” color. A color recalled after a delay is matched less precisely than one seen at the same time, and this loss of precision increases with the delay (Hanawalt & Post, 1942; Burnham & Clark, 1954, 1955; Hamwi & Landis, 1955; Newhall, Burnham, & Clark, 1957; Nilsson & Nelson, 1981; Uchikawa & Ikeda, 1981, 1986; Uchikawa, 1983; Pérez-Carpinell, Baldoví, de Fez, & Castro, 1998; Nemes, Parry, Whitaker, & McKeefry, 2012). Remembered colors also tend to be more saturated than the original (Newhall et al., 1957; Siple & Springer, 1983), as observed for familiar colors such as sky, skin, and foliage (Bartleson, 1960, 1961; Yendrikhovskij, Blommaert, & de Ridder, 1999; Bodrogi & Tarczali, 2001). On this view, a remembered color is the original color degraded by noise in mechanisms tuned to the sensory dimensions of color (Magnussen, 2000; Nemes et al., 2012). In a uniform color space, where distance represents perceptual color difference, such noise should scatter remembered colors around the original without a systematic direction.

A different view comes from the categorical structure of color. Languages divide color into a small number of basic terms, with eleven commonly identified in English and Japanese (Berlin & Kay, 1969; Kay & McDaniel, 1978; Uchikawa & Boynton, 1987; Lin, Luo, MacDonald, & Tarrant, 2001; Kuriki et al., 2017). Their focal colors—the best examples of each category—show substantial agreement across languages (Heider, 1972; Regier, Kay, & Cook, 2005; Lindsey & Brown, 2006), and their regions in a uniform color space are relatively stable across observers (Boynton & Olson, 1987, 1990; Boynton, MacLaury, & Uchikawa, 1989; Uchikawa, Uchikawa, & Boynton, 1989; Uchikawa, Kuriki, & Shinoda, 1993; Sturges & Whitfield, 1995). Whether these categories arise primarily from language or from vision remains debated (Kay & Kempton, 1984; Davidoff, Davies, & Roberson, 1999; Franklin & Davies, 2004; Regier & Kay, 2009; Skelton, Catchpole, Abbott, Bosten, & Franklin, 2017; Zaslavsky, Kemp, Regier, & Tishby, 2018; Witzel, 2019; de Vries, Akbarinia, Flachot, & Gegenfurtner, 2022; Garside, Chang, Selwyn, & Conway, 2025). Regardless of their origin, color categories may provide a structure that shapes how colors are retained in memory.

Focal colors are remembered better than other colors (Heider, 1972; Heider & Olivier, 1972), and recognition after a delay depends on the observer’s color terms (Bornstein, 1976; Lucy & Shweder, 1979; Roberson, Davies, & Davidoff, 2000; Roberson, Davidoff, Davies, & Shapiro, 2005). Categorical perception is particularly evident across a delay (Bornstein & Korda, 1984; Harnad, 1987; Pilling, Wiggett, Özgen, & Davies, 2003; Witzel & Gegenfurtner, 2013, 2015, 2018), suggesting that categories influence memory rather than sensory coding alone. Two colors are harder to distinguish after a delay when they belong to the same category (Boynton, Fargo, Olson, & Smallman, 1989), and colors recalled for a hue on a CRT line tend to remain within its category (Uchikawa & Shinoda, 1996). In color working memory, reproduced hues are biased away from category boundaries and toward category centers (Bae, Olkkonen, Allred, & Flombaum, 2015; Persaud & Hemmer, 2016; Hardman, Vergauwe, & Ricker, 2017; Pratte, Park, Rademaker, & Tong, 2017; Panichello, DePasquale, Pillow, & Buschman, 2019; Wilschut & Mathôt, 2022; Sun, Yang, & Wang, 2024), while verbal labels can improve color memory (Donkin, Nosofsky, Gold, & Shiffrin, 2015; Souza & Skóra, 2017; Hasantash & Afraz, 2020; Souza, Overkott, & Matyja, 2021; Overkott & Souza, 2022). Together, these findings suggest that remembered colors tend to remain within their category and shift toward its focal color.

The two views make different predictions in a three-dimensional color space (Figure 1a). If memory simply blurs, colors mistaken for the original should lie nearby in all directions. If memory is categorical, they should remain within the same category and be biased toward its focal color rather than its boundary. For colors near a category boundary, the predictions differ more clearly. The categorical view predicts that a color will be remembered as belonging to one category or the other, so colors mistaken for it should fall predominantly on one side of the boundary on one occasion, but potentially on the other side on another occasion (Figure 1a(iii)). Previous studies have examined only one dimension of color, such as a line or circle of hues on a display (Uchikawa & Shinoda, 1996; Bae et al., 2015; Hardman et al., 2017; Sun et al., 2024), or a single color category (Boynton, Fargo, et al., 1989). No study has tested, across an entire uniform color space using physical samples, which colors are mistaken for a remembered color and whether these errors follow each observer’s own color categories after accounting for perceptual distance.

**Figure 1.**
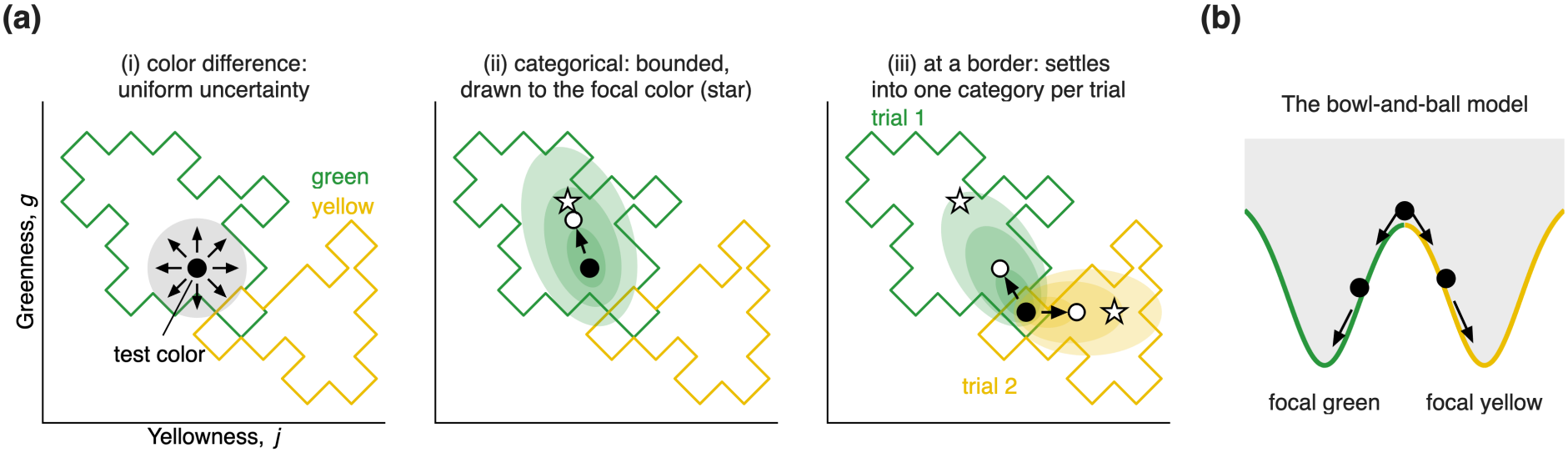
Conceptual illustration of the two accounts of memory for a color. (a) A color (black disc) on the *j*-*g* plane of the OSA space, inside the green category in (i) and (ii) and on the green–yellow boundary in (iii). (i) If memory blurs the color, the colors taken for it lie within some distance of it in every direction (gray disc and black arrows). (ii) If memory is categorical, they stay within the category and extend toward its focal color (star); the arrow marks the shift of the remembered color (white circle). (iii) A color at a boundary falls on one side on one occasion (trial 1) and may fall on the other side on another (trial 2), shifting toward that category’s focal color (arrows and white circles). (b) The bowl-and-ball model: categories as bowls along one direction of color space, focal colors at their bottoms, the boundary at the rim; a remembered color (black discs, the ball) rolls toward a bottom, and from the rim either way (arrows).

Here we report three experiments using the 424 chips of the OSA Uniform Color Scales (OSA-UCS, MacAdam, 1974, 1978), which sample a uniform color space on a regular lattice. In Experiment 1, observers viewed one chip and, after 30 s, searched for it among all 424 using a four-stage cascade selection, progressively narrowing the candidates until choosing one. The chips retained at each stage mapped the colors that could match the remembered color at different levels of confidence. In Experiment 2, the chips were simulated on a CRT and observers reproduced the remembered color by moving through the OSA lattice. In Experiment 3, observers remembered three colors simultaneously and judged whether each of 406 test colors could be one of them.

Each observer also named every color using the 11 basic color terms and selected the focal color of each category, allowing memory errors to be compared with their own category structure. We compared these errors with a null model that had exactly the observed uncertainty but no directional bias. This control is important because the OSA lattice varies in density and color categories differ in size, creating chance differences in how often nearby colors share a category. Effects beyond the null model therefore reveal categorical structure in memory. The results of each experiment follow the same order. We first establish how accurate memory was, which fixes the amount of uncertainty the null model must match. We then ask the three questions of Figure 1: whether the colors taken for the remembered color stayed within its category, whether the remembered color drifted toward the focal color, and whether a color at a boundary was remembered on one side of it.

## 2. General methods

### 2.1 The OSA chips and the color space

The stimuli were the 424 chips of the OSA Uniform Color Scales (MacAdam, 1974, 1978; Nickerson, 1981), consisting of matte acrylic paint on 2-inch-square paper. The space has three axes: lightness *L*, yellowness *j* (negative for blue), and greenness *g* (negative for red). Chips occupy lattice points at which *L*, *j*, and *g* are either all odd or all even integers. The 12 nearest neighbors of each chip are therefore equidistant, at a distance of 2 according to the OSA metric, √(2ΔL^2^ + Δj^2^ + Δg^2^) (MacAdam, 1974). We use this metric throughout as the perceptual distance between colors. Figure 2a shows the chips at their 13 lightness levels. The gamut is limited by the available paints, with no saturated red, no white or black, and relatively few chips at the lightest and darkest levels.

**Figure 2.**
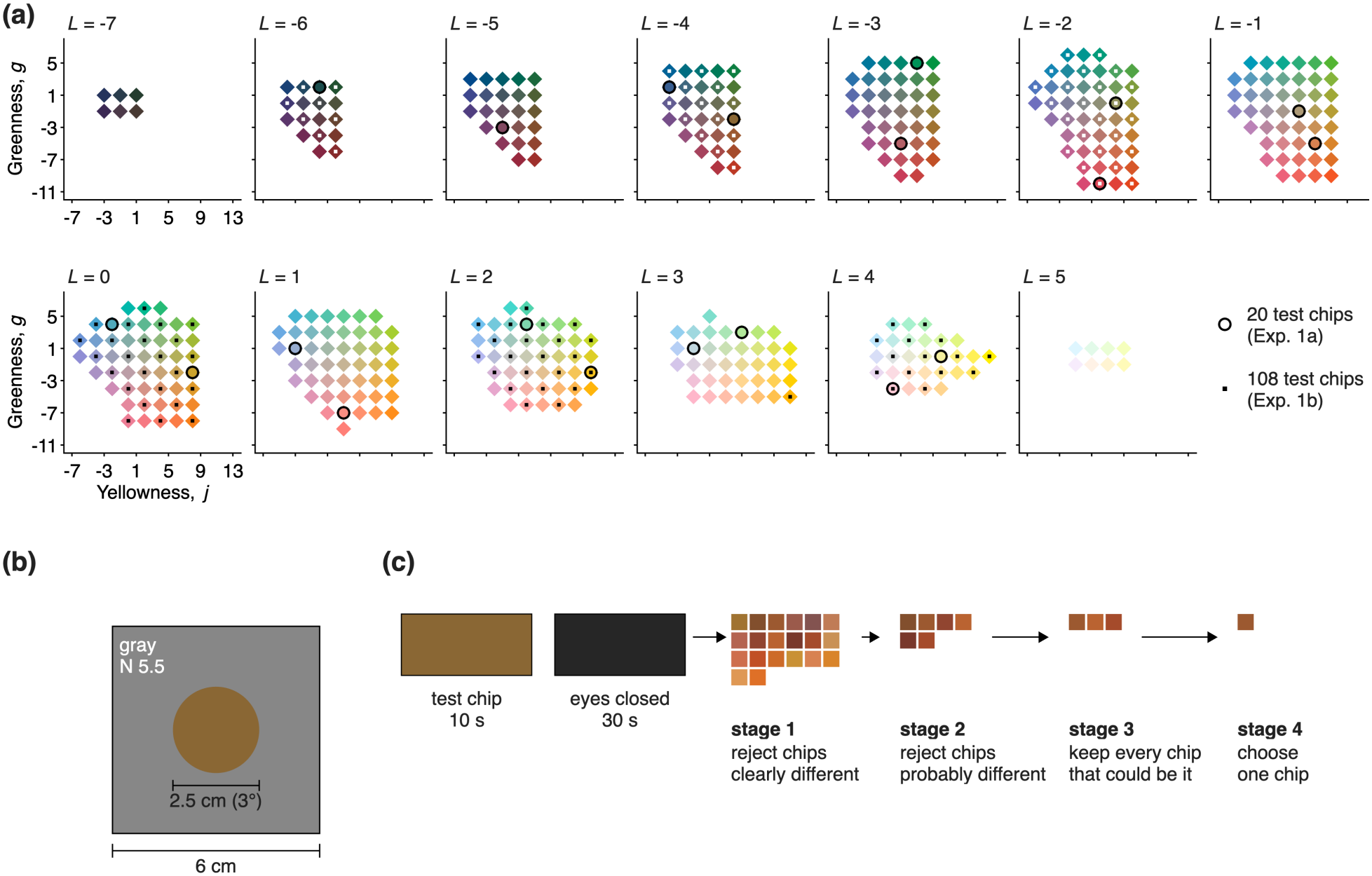
Stimuli and cascade procedure (Experiment 1). (a) The 424 OSA chips at their 13 lightness levels *L*, plotted in the *j*-*g* plane in their own colors (sRGB renderings of measured chromaticities). Rings indicate the 20 test chips in Experiment 1a; dots (black, or white at dark lightness levels) indicate the 108 test chips in Experiment 1b. (b) A chip in its 6-cm-square gray holder (Munsell N 5.5), with a 2.5-cm aperture (3° at 50 cm), viewed under D65 fluorescent illumination at 500 lx. (c) Trial procedure: observers viewed the test chip for 10 s (5 s in Experiment 1b), closed their eyes for 30 s, and then sorted all 424 chips in four stages. They rejected chips that were clearly different (stage 1), then those probably different (stage 2), retained all chips that could match the remembered color (stage 3), and finally selected one (stage 4).

Each chip was presented in a 6-cm-square holder of neutral gray paper (Munsell N 5.5, close to OSA chip [−2, 0, 0]) through a 2.5-cm circular aperture (Figure 2b). A neutral surround of intermediate lightness was used because categorical naming of surface colors depends on the surround (Uchikawa, Uchikawa, & Boynton, 1989). The chips were viewed from approximately 50 cm in a booth illuminated by D65 fluorescent lamps at 500 lx, with the table covered in the same neutral gray and the remainder of the booth black. The aperture subtended approximately 3°.

### 2.2 Categorical color naming

Each observer named every chip (Experiment 1) or CRT color (Experiments 2 and 3) using one of the 11 basic color terms in Japanese: aka, ao, ki, midori, murasaki, daidai, pinku, cha, kuro, shiro, and hai (red, blue, yellow, green, purple, orange, pink, brown, black, white, and gray). They then selected the best example of each category, its focal color. Naming was performed under the same viewing conditions as the memory experiment, one color at a time, and repeated in a second session (five sessions for observer O10 in the CRT experiments). A color was assigned to an observer’s category only if it received the same name in every session (for O10 on the CRT, in at least four of the five sessions, as in the original analysis). Colors named differently across sessions (11–17% of colors, all near category boundaries) were considered unclassified and excluded from measures that depended on category membership.

### 2.3 The null model

Each measure was compared with a null model that preserved the observed uncertainty of memory but removed any directional bias. For the cascade data, the model retained at each stage of each trial the same number of chips as the observer. Chips were sampled with a probability that depended only on their distance from the test chip, based on the observer’s overall probability of retaining chips at that distance and stage across all trials. For the memory matches (Experiment 2) and recognition data (Experiment 3), the model displaced each remembered color from the test color by the observed distance in a random direction and selected the nearest color on the OSA lattice. Each trial of Experiment 1 was simulated 200 times and each match of Experiment 2 100 times; in Experiment 3, each accepted color was displaced from the nearest test color in 20 random directions.

The model therefore preserved the number and distances of selected colors while accounting for the uneven density of the OSA lattice and differences in category size. Any systematic difference between the observed data and the null model reflects structure in memory beyond these factors.

### 2.4 Observers

Ten male students took part, aged 22 to 24, all with normal color vision by the Ishihara plates (Ishihara, 1997). They are labeled O1 to O10. Experiment 1a: O1 to O4 (O3 and O4 without previous experience of psychophysical experiments). Experiment 1b: O5 to O7 (O7 without previous experience). Controls: O8 and O9 (verbal suppression), O3 and O4 (selection from the color name). Experiment 2: O5, O7 and O10. Experiment 3: O10 and O5. O10 is an author (T.S.). All participants received detailed information about the experimental procedures and gave written informed consent before taking part. The experiment was conducted in accordance with the Declaration of Helsinki, except for preregistration. Observers could take a break whenever they wished and were free to stop at any point.

## 3. Experiment 1: cascade selection among the 424 chips

### 3.1 Methods

#### 3.1.1 Procedure

The observer viewed the test chip in its holder for 10 s, with instructions to remember the color itself rather than name it. They then closed their eyes for 30 s while the experimenter shuffled the test chip among the other 423 chips, which were laid out in random order. The observer searched for the remembered color in four stages (Figure 2c). At stage 1, they set aside every chip clearly different from the remembered color. At stage 2, they removed those probably different. At stage 3, they retained all chips that could be the test chip. At stage 4, they selected the single most likely chip. No instruction was given about how many chips to retain.

The experimenter recorded the chips retained at each stage. After stage 4, the observer was told whether the test chip had been among them but was not shown it again. Each trial took approximately 10 min.

#### 3.1.2 Experiment 1a

Twenty test chips sampled the color space evenly, excluding the chips on the achromatic axis (*j* = *g* = 0), which would have been easy to identify against the gray holder (Figure 2a). Four observers remembered each test chip twice, in two sessions of 20 trials. Trial order was randomized while avoiding successive presentation of similar colors.

#### 3.1.3 Experiment 1b

One hundred and eight test chips sampled the color space evenly and were each remembered once by three observers, at a rate of approximately six trials per day. Two changes were introduced to reduce the use of verbal labels. The test chip was presented for 5 s rather than 10 s, and during a 25-s period around its presentation, observers repeatedly subtracted three aloud from a three-digit number provided by the experimenter. All three observers reported that the subtraction task left no opportunity to think about anything else.

#### 3.1.4 Control conditions

Two additional conditions tested the role of color names more directly.

First, a verbal-suppression control allowed comparison within the same observers and test chips. O8 and O9 remembered 10 test chips twice while counting aloud from 10 s before until 10 s after presentation (O8 backward by ones; O9 by twos), and then remembered the same chips twice without counting (O9 completed five of the ten chips in the second of these sessions).

Second, a name-based condition removed visual memory altogether to test what could be recovered from a color name alone. At least three months after their memory sessions, O3 and O4 freely named 80 chips in their own words, including the 20 test chips of Experiment 1a. At least one day after this naming, so that the chips themselves were no longer in memory, the experimenter read aloud the name the observer had given each test chip, and the observer selected chips that could be described by that name using the same four-stage procedure. Each observer completed this condition twice, each time with a new naming session.

#### 3.1.5 Analysis

For the chips retained at each stage of each trial we calculated the number of chips, their mean distance from the test chip, and four measures of their relation to the observer’s own color categories: (1) category purity, the largest proportion of retained chips belonging to a single category; (2) test-category share, the proportion belonging to the test chip’s category; (3) focal shift, the displacement of the centroid from the test chip projected onto the direction toward the focal chip of its category; and (4) chroma shift, the change in the centroid’s chroma, defined as distance from the achromatic axis in the *j*-*g* plane. The latter two measures were undefined when the test chip had no consistent category or belonged to an achromatic category. Each measure was compared with the corresponding null-model prediction; unless stated otherwise, the observed and the null values are compared by a paired *t* test across the seven observers (each observer’s mean against the null mean for the same trials). The reason for each measure is given with its result.

### 3.2 Color naming

Every analysis that follows reads an observer’s memory data against that observer’s own color categories, so we first ask to what extent those categories were stable within an observer and shared between observers. Figure 3 shows the naming of all 424 chips by the seven observers of Experiments 1a and 1b, who named the chips under the same conditions and with the same procedure. Individual observers gave the same name to 83–89% of chips across the two naming sessions, with inconsistently named chips lying mainly at category boundaries. Out of 424 chips, all seven observers agreed on the category of 207 chips, and a majority agreed on a further 145. The remaining 72 chips, for which there was no majority, were mostly low-saturation colors near the center of the space (Figure 3a, c). Focal chips were also similar across observers for most categories (Figure 3b). The categories were thus consistent enough to serve as the frame for each observer’s memory data.

**Figure 3.**
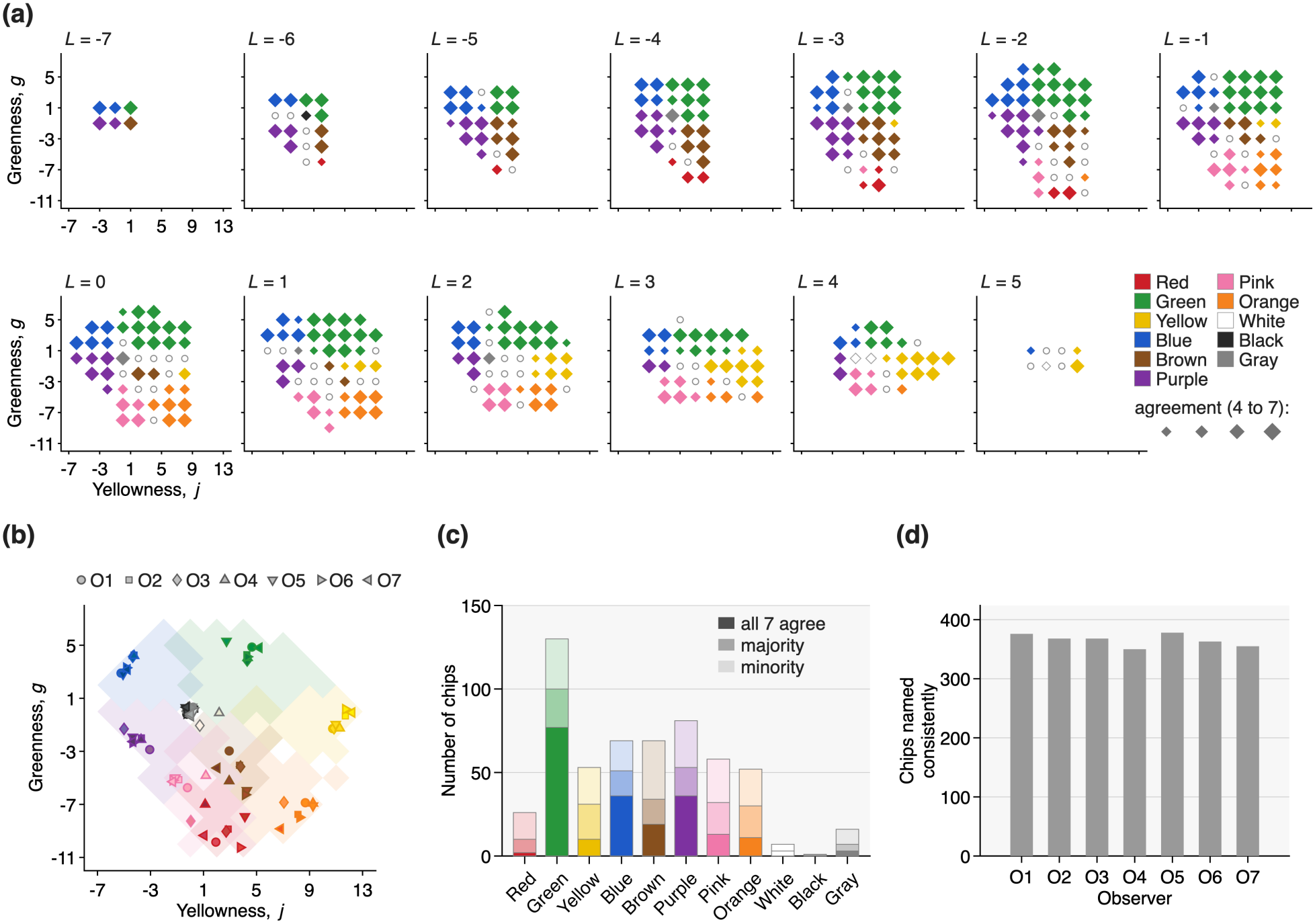
Categorical color naming in Experiments 1a and 1b. (a) Majority category of each chip, as a tile in the category’s color; tile size indicates agreement among observers (4–7), and open circles indicate no majority. (b) Focal chips of each observer (one symbol per observer, O1–O7) for the eight chromatic categories, filled with the chip’s color and outlined in the category’s color, over the majority category regions projected across lightness. (c) Number of chips given each category name by any observer: by all seven (dark), by a majority of four to six (mid), or by fewer than four (light). (d) Number of chips named consistently across the two sessions by each observer.

### 3.3 Example trials of the memory task

Before the summary measures, five trials show what the cascade data look like and how the three cases of Figure 1 appear in them. Figure 4 plots the test chip and the final choice of each trial over the observer’s own category regions and focal colors. For colors within a category, the retained chips and the final choice generally remained in that category (17 of the 20 chips retained at stage 1 in Figure 4a, and 14 of 15 in Figure 4b). In Figure 4a the final choice appears to lie at the brown–orange boundary in the *j*-*g* plane (top row), but the *j*-*L* plane shows that it is separated from the orange region by lightness and is a brown chip (bottom row). For the same chip near a pink–orange boundary, O1 retained mainly pink chips and chose a pink chip in one session (14 of 20 chips at stage 1), and retained mainly orange chips and chose an orange chip in the other (13 of 25; Figure 4c, d), the behavior predicted in Figure 1a(iii). In contrast, for a poorly defined color near the intersection of brown, green, and gray, the retained chips remained distributed across categories (9 brown, 8 green, and 1 gray of 23 at stage 1; Figure 4e). The following sections quantify these patterns over all trials.

**Figure 4.**
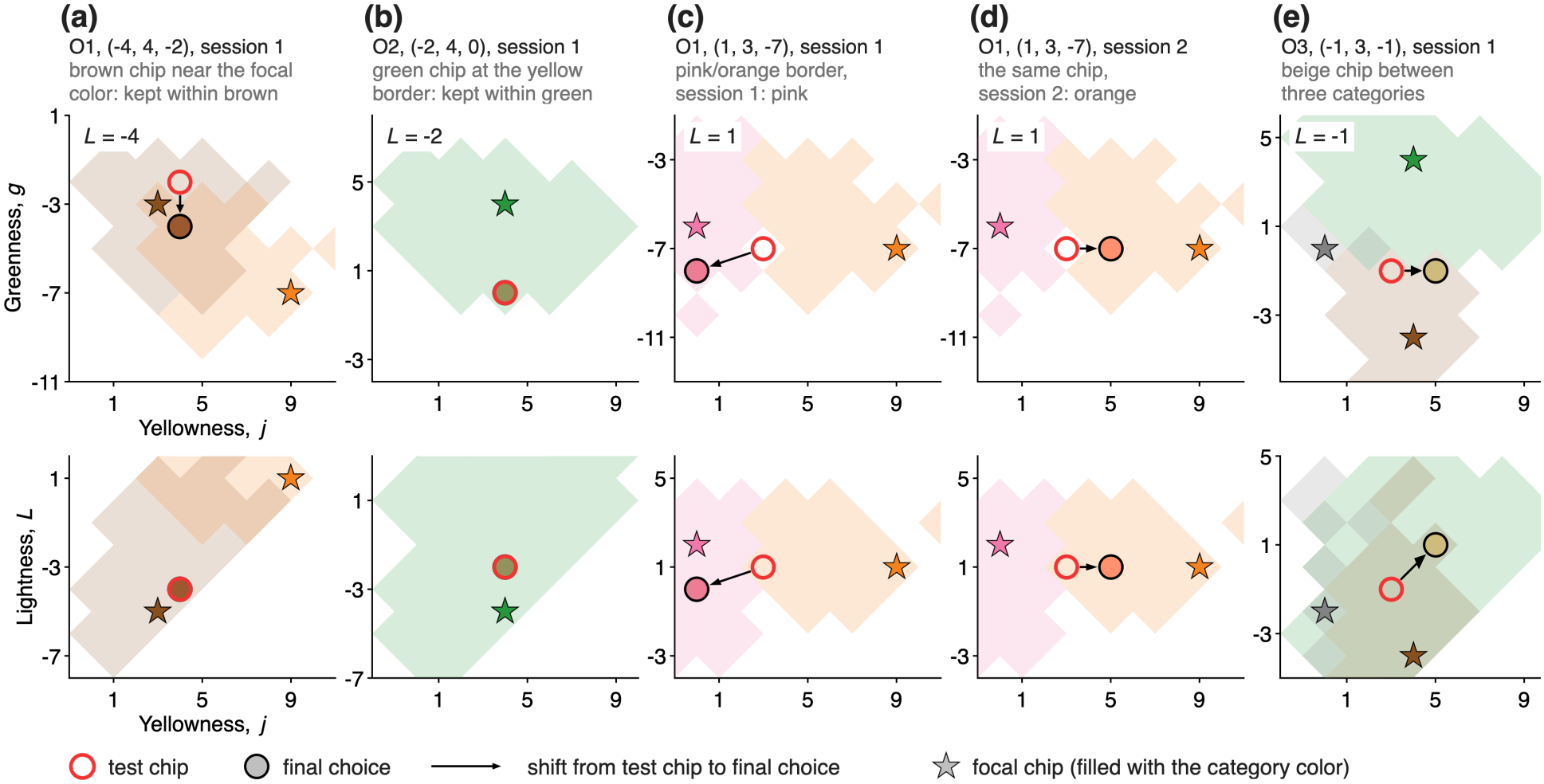
Five example trials from Experiment 1a, in the *j*-*g* (top; the test chip’s lightness *L* is given) and *j*-*L* (bottom) planes, in a window around the retained chips at the same scale in every panel. The red ring indicates the test chip and the black-edged circle, filled with the chip’s color, the final choice; the black arrow marks the shift from one to the other. Shaded regions are the observer’s categories projected onto each plane, and stars filled with the category color indicate the observer’s focal chips. (a) Brown near focal brown. (b) Green near the yellow boundary. (c, d) The same color at the pink–orange boundary in two sessions. (e) A color near the intersection of brown, green, and gray.

### 3.4 Accuracy of memory

The first question is how much the remembered color had drifted, because the null model must be given exactly this amount of uncertainty before the direction of the errors can be examined. Figure 5 summarizes the 484 trials from Experiments 1a and 1b (160 trials from Experiment 1a, four observers × 20 chips × 2 sessions; 324 from Experiment 1b, three observers × 108 chips). Over all trials, observers retained an average of 21.8 (s.d. 11.4), 8.1 (5.2), and 2.8 (1.2) chips after stages 1–3 (Figure 5a shows the means over observers: 20.6, 7.6, and 2.8). The mean distance of the retained chips from the test chip fell from 3.5 OSA units at stage 1 to 2.6 for the final choice, slightly more than the 2 units between neighboring chips (Figure 5b). The final choice exactly matched the test chip in 13% of trials and was one of its 12 nearest neighbors in a further 41%. Memory was thus accurate to approximately one lattice step (i.e. 2.0 OSA units). The null model reproduces these numbers of chips and distances in every trial; what follows asks where, around the test chip, the retained chips lay.

**Figure 5.**
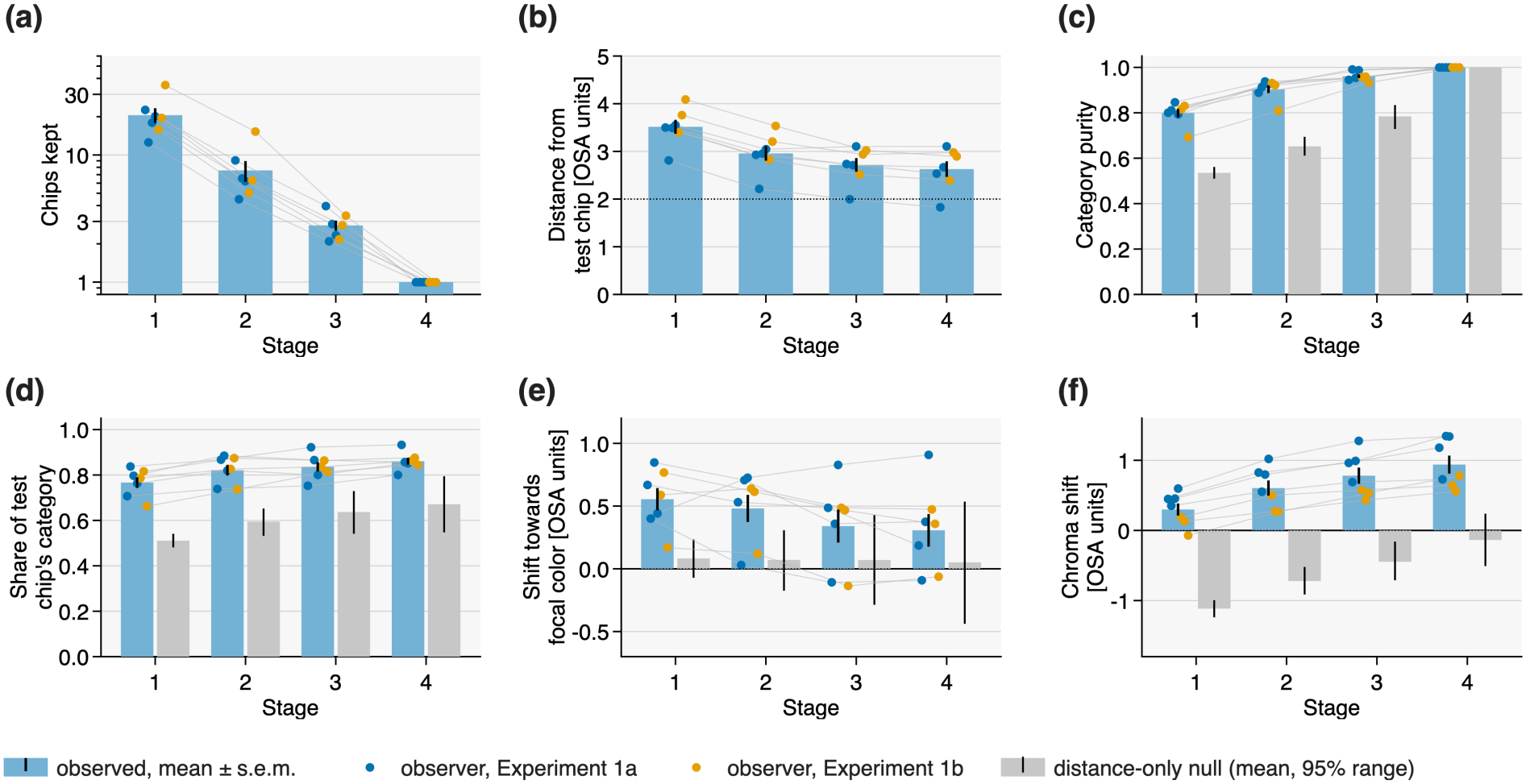
Summary of Experiments 1a and 1b (seven observers, 484 trials). Blue bars: mean over observers, with the standard error as a line; circles: individual observers (blue, Experiment 1a; orange, Experiment 1b), joined across stages; gray bars: the distance-matched null model (mean, with the 95% range of the null means as a line). (a) Number of retained chips. (b) Mean distance from the test chip; dotted line, the distance between neighboring chips (2 OSA units). (c) Category purity. (d) Proportion belonging to the test chip’s category. (e) Centroid shift toward the focal color. (f) Change in chroma.

### 3.5 The retained chips stayed within the category

If memory is categorical, the chips an observer could not tell from the remembered color should belong to its category, and more of them than the nearest chips alone would supply. Two measures test this against the null model: the category purity of the retained set and the share of the test chip’s own category. Purity increased from 0.80 at stage 1 to 0.96 at stage 3, compared with 0.54 and 0.78 for null sets of the same sizes at the same distances (Figure 5c; all observers above the null; stages 1–3, *t*(6) ≥ 11.1, all *p* < 10^-4^). Similarly, 0.77 of the stage-1 chips belonged to the test chip’s own category, compared with 0.51 under the null, and 0.86 of the final choices, compared with 0.67 (Figure 5d; every stage, *t*(6) ≥ 11.4, *p* < 10^-4^). The retained sets were thus far more categorical than their distances from the test chip would produce.

### 3.6 Drift toward the focal color, and saturation

The categorical account also predicts a direction within the category: the remembered color should drift toward the focal color (Figure 1a(ii)). A second, classical bias is that remembered colors become more saturated (Newhall et al., 1957). Both were measured as displacements of the retained set’s centroid from the test chip. The centroid shifted toward the focal color of the test chip’s category by 0.56 OSA units at stage 1 and 0.31 for the final choice, compared with 0.08 or less under the null (stage 1, *t*(6) = 5.7, *p* = 0.001; stage 4, *t*(6) = 2.0, *p* = 0.09; Figure 5e). Its chroma exceeded that of the test chip at every stage, by 0.30 at stage 1 and 0.94 for the final choice (Figure 5f; against the null, stage 1, *t*(6) = 17.9, *p* < 10^-5^; stage 4, *t*(6) = 8.1, *p* < 0.001). The null model instead predicts a decrease in chroma (−1.12 at stage 1, −0.14 at stage 4), because the OSA lattice is denser near the achromatic axis: chips drawn at random at a given distance from a test chip lie more often on its less saturated side. The observed increase in saturation is therefore not an artifact of the stimulus set.

### 3.7 A color near a boundary was remembered on one side of it

The sharpest difference between the two accounts of Figure 1 concerns colors near a category boundary. If memory blurs, such a color should be confused with chips on both sides of the boundary. If memory is categorical, it should be remembered on each occasion as a member of one category, so that the retained set lies on one side of the boundary, although which side may differ from one occasion to the next (Figure 1a(iii)). These are two separate questions, and Figure 6a and b answer them in turn: Figure 6a asks whether the retained set of a border chip was confined to one category on a given occasion, by its purity at each stage; Figure 6b asks whether that category was the same when the chip was remembered again, which only Experiment 1a, with two sessions per chip, can tell. We classified each test chip as interior if all 12 of its nearest lattice neighbors (at a distance of 2 OSA units) carried the same name as the chip itself in the observer’s naming, and otherwise as a border chip; test chips the observer had not named consistently (68 of the 484 trials) were counted as border chips. For interior chips purity was 0.94, 0.98, and 1.00 at stages 1–3 (null: 0.74, 0.83, 0.90); for border chips it was lower, 0.77, 0.89, and 0.95, but well above its null of 0.50, 0.62, and 0.77 (Figure 6a; at stage 2, *t*(6) = 10.4 and 14.8, both *p* < 10^-4^). A color near a boundary was thus remembered within one category rather than between categories. Whether that category changed between occasions was tested in Experiment 1a, where each chip was remembered twice: the majority category of the retained set was the same in both sessions for all interior chips but for only 78% of border chips, more often than the 58% expected if the side were drawn at random on each occasion (null; paired *t* test over the four observers, *t*(3) = 3.5, *p* = 0.04; Figure 6b). A border color was thus remembered on one side of the boundary each time, but not always on the same side.

**Figure 6.**
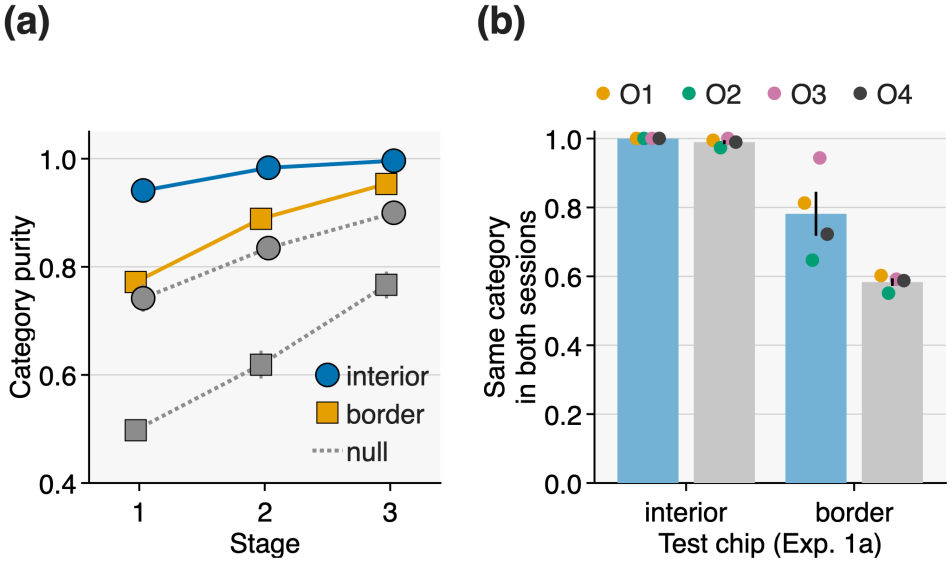
Colors at a category boundary in Experiment 1. (a) Within one occasion: category purity at stages 1–3 for test chips in the interior of a category (circles) or near a boundary (squares), observed (colored) and under the null (gray, dotted); means with standard errors over observers. (b) Between occasions: proportion of test chips whose retained set had the same majority category in the two sessions of Experiment 1a, for interior and border chips, observed (blue) and null (gray); dots, observers (key above the panel); error bars, standard error over observers.

### 3.8 Color names were not needed

The categorical structure could reflect the color’s name rather than its memory: an observer who silently names the chip "green" and later searches for green chips would produce the same data. We addressed this possibility with two control conditions, each run with two observers. Figure 7 shows category purity and distance from the test chip for these conditions at every stage, pooling the trials of the two observers within each condition. In the first control, O8 and O9 remembered the same chips with and without counting aloud, which blocks verbal rehearsal (Figure 7, left column). In the second control, O3 and O4 selected chips not from memory but from the free color names they had given the test chips months earlier, and these name-based selections were compared with the same observers’ memory selections of the same chips (Figure 7, right column). Counting aloud did not remove the categorical structure: the sets of O8 and O9 remained purer than the null model predicts at every stage, with and without counting (at stage 1, paired *t* tests over the pooled trials of the two observers, *t*(39) = 11.9 with counting and *t*(34) = 12.5 without, both *p* < 10^-13^), and purity did not differ between the two conditions (Figure 7a; *t*(73) = −1.7, *p* = 0.10 at stage 1, *p* ≥ 0.30 at later stages). Conversely, a name alone produced sets as pure as memory did: the purity of the name-based sets of O3 and O4 was far above the null and did not differ from that of their memory sets (Figure 7b; *t*(158) = −1.6, *p* = 0.11 at stage 1, *p* ≥ 0.17 at later stages).

**Figure 7.**
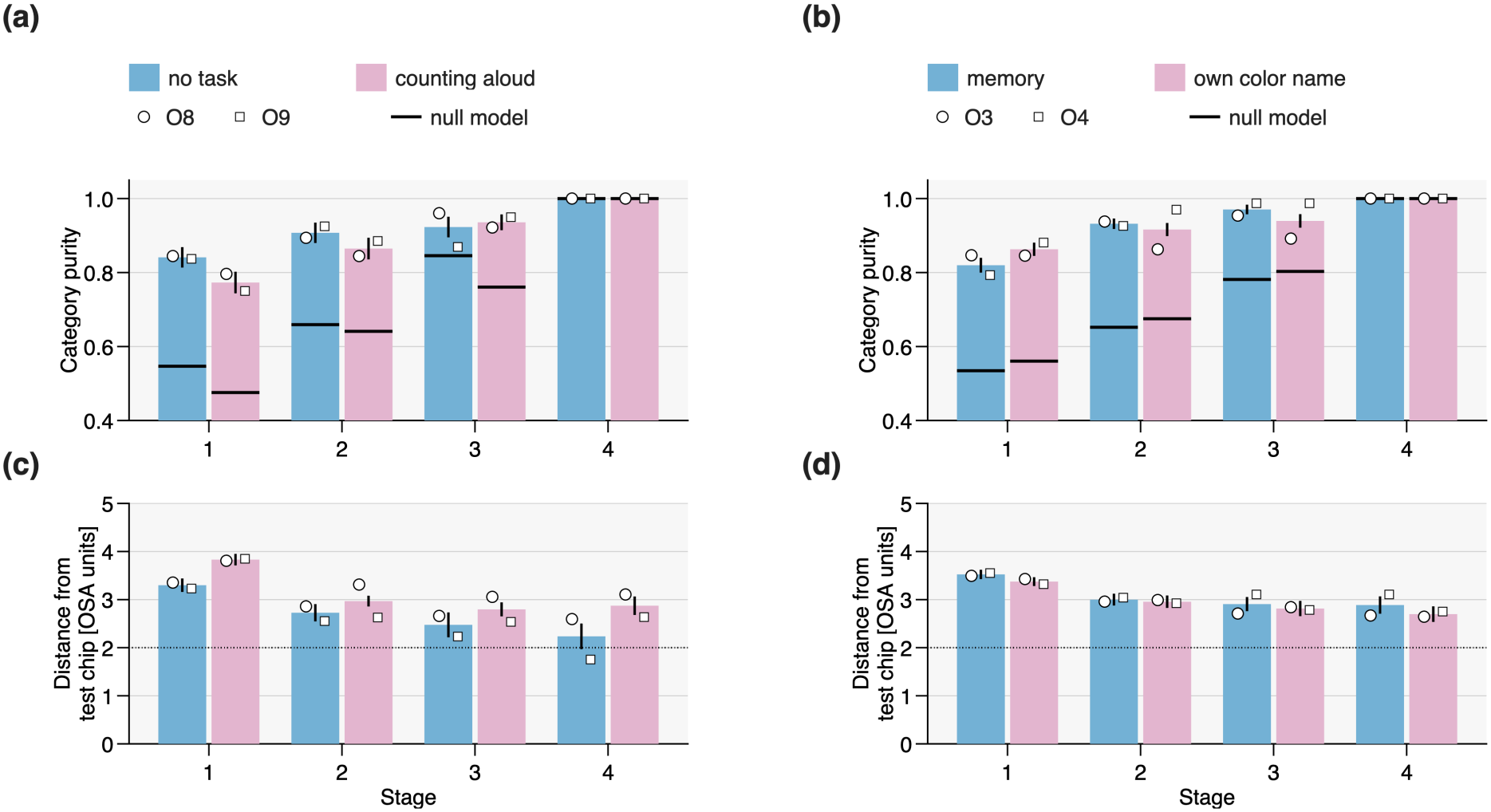
Role of color names in Experiment 1, by stage of the cascade. Left column: O8 and O9 remembered the same chips without any task (blue) and while counting aloud (pink). Right column: O3 and O4 selected chips from memory (blue) or from their own free color name for each chip, given months earlier (pink). Bars: mean over the trials of the two observers, with the standard error over trials as a line; symbols: the means of the two observers (circle and square, as in the keys); black marks: the null model. (a, b) Category purity. (c, d) Mean distance of the retained chips from the test chip; dotted line, one lattice step.

Figure 7c, d shows the distance of the retained chips from the test chip. Counting aloud lowered the precision of memory: the chips retained by O8 and O9 lay farther from the test chip while counting than without the task (at stage 1, 3.8 versus 3.3 OSA units, *t*(73) = 2.9, *p* = 0.005; for the final choice, 2.9 versus 2.2, *t*(73) = 2.0, *p* = 0.05; Figure 7c), whereas name-based selections lay at the same distance from the test chip as memory selections (*p* ≥ 0.27 at every stage; Figure 7d). The name-based sets also shifted toward the focal color and toward higher chroma, as the memory sets did (not shown; focal shift, *p* ≥ 0.69 at every stage; chroma shift, *p* ≥ 0.16 at stages 1–3, and 0.91 versus 1.34 for the final choice, *t*(158) = 2.0, *p* = 0.049). A verbal description can thus reproduce the categorical structure of color memory, but verbal rehearsal is not necessary for that structure to emerge.

## 4. Experiment 2: memory matching on a CRT

### 4.1 Methods

The OSA chips were simulated on a 13-inch CRT (Macintosh II, 8 bits per gun) from their measured chromaticities under D65. Luminances were scaled to bring nearly all colors within the CRT gamut, with OSA gray (−2, 0, 0) at 20 cd/m^2^. Intermediate lightness levels were added to the OSA lattice, giving 1355 colors through which observers could move in one-step increments along the *L*, *j*, and *g* axes. Stimuli were 2.4° squares presented on a gray surround in a dark booth.

On each trial, observers viewed a test color for 5 s, followed by the gray surround for 30 s, and then adjusted a patch from gray until it matched the remembered color (Figure 8a). The 203 test colors sampled the OSA space, and three observers matched each color five times; O5 and O7 matched 100 of the colors a sixth time. Observers were instructed not to name the colors. They also named the 1355 colors and selected the focal color of each category.

**Figure 8.**
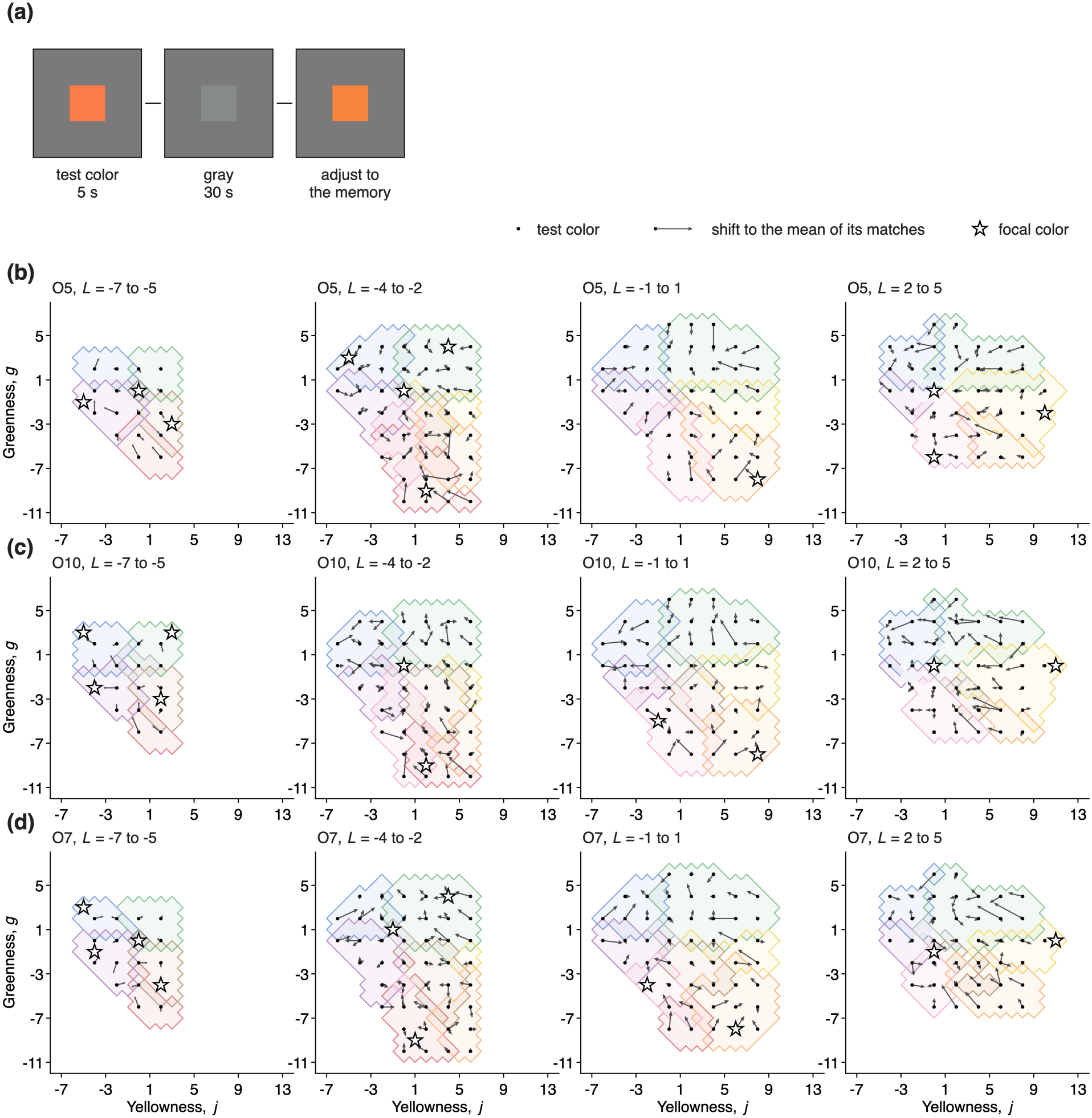
Memory matching on the CRT (Experiment 2). (a) Trial procedure: 5-s presentation, 30-s delay, and adjustment of a patch from gray through the 1355 colors of the OSA lattice. (b–d) The shift of the memory matches of O5, O10, and O7 (one observer per row). An arrow runs from each of the 203 test colors (black dot) to the mean of its matches in the *j*-*g* plane; panels by band of lightness of the test color (columns; the band is given above each panel), over the observer’s category regions at those lightness levels and the observer’s focal colors (stars).

### 4.2 Results

Experiment 2 asked whether the structure found with physical chips holds when the observer reproduces the remembered color on a display, with no chips present to compare and with the finer sampling of 1355 colors. Figure 8b–d shows, for each of the 203 test colors and each observer, the shift from the test color to the mean of its matches (1015 matches for O10, and 1115 each for O5 and O7), over the observer’s own categories. Accuracy was first checked, as in Experiment 1, to set the uncertainty of the null model: it was similar, with 62–66% of the matches of each observer within one lattice step of the test color (Figure 9a).

**Figure 9.**
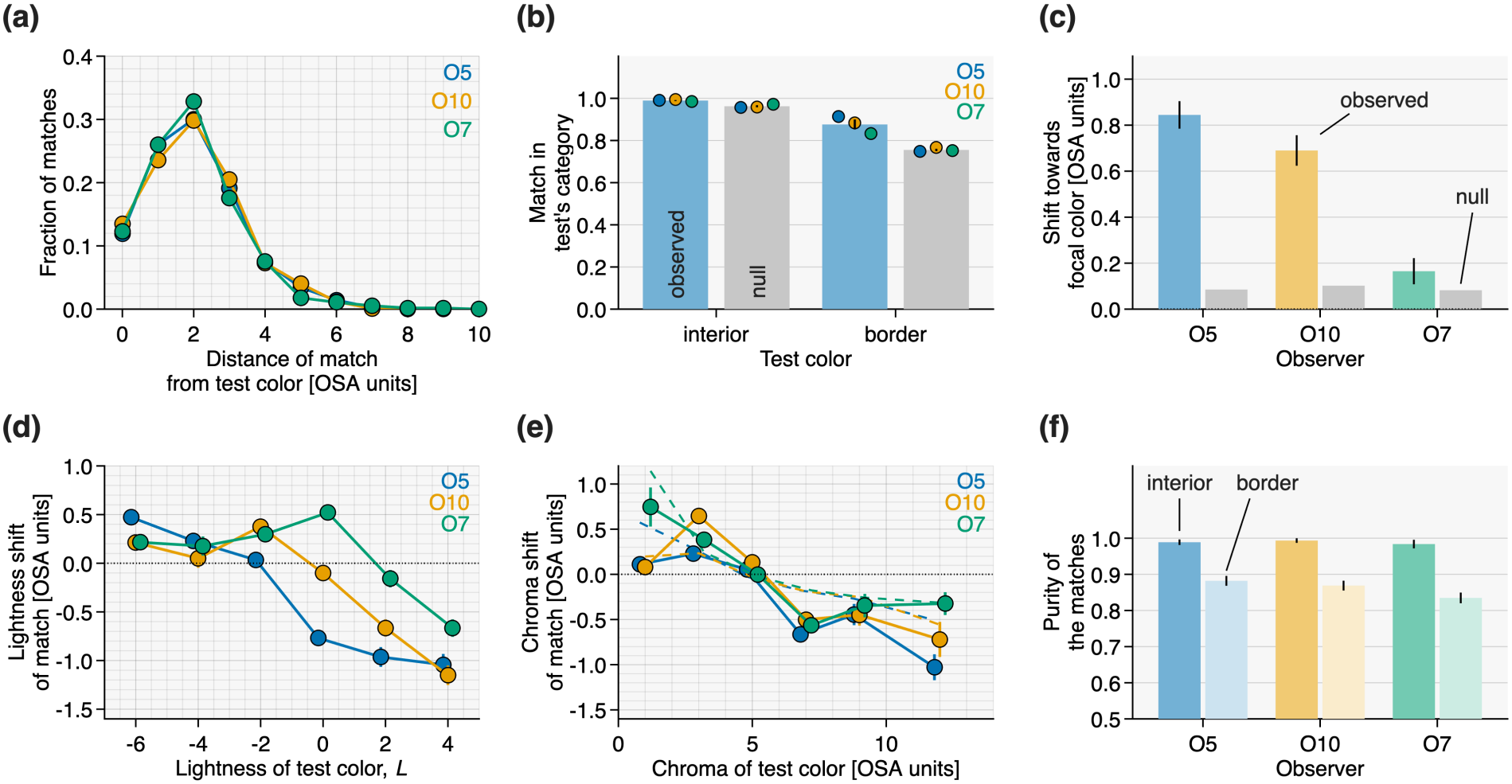
Memory matches in Experiment 2 (three observers). (a) Distribution of the distance between test and matched colors (203 test colors × 5 or 6 matches per observer). (b) Proportion of matches remaining in the test color’s category for interior and border colors, observed (blue) and null (gray); dots, observers; error bars, standard error over observers. (c) Shift toward the focal color (matches that moved; means with standard errors), observed and null. (d) Lightness and (e) chroma of the match minus that of the test color, by test lightness and chroma; error bars, standard errors over matches; dashed, the null. (f) Category purity across the matches to each test color, for interior and border test colors, with standard errors over test colors.

We then asked, as for the chips, whether a color near a category boundary was matched on one side of it. Test colors were again classified as interior when all their lattice neighbors shared their category and as border colors otherwise, and the proportion of matches that stayed in the test color’s category was compared with the null. For interior test colors, 99% of matches remained in the original category, which the null also predicts (96–97%), because almost every nearby color shares the category. For border colors, where the null leaves room for an effect, 83–91% of matches remained in the original category, compared with 75–77% under the null (Figure 9b). The repeated matches to the same border color also tended to fall within one category (Figure 9f), as the retained sets of Experiment 1 did.

The drift toward the focal color was tested as in section 3.6. Matches shifted toward the focal color for O5 and O10 (0.85 and 0.69 OSA units, versus 0.09–0.10 under the null; paired *t* tests over matches against the null, *t*(825) = 13.5 and *t*(717) = 9.5, both *p* < 10^-19^), but not for O7 (0.17, *t*(804) = 1.5, *p* = 0.14; Figure 9c). O7 nevertheless showed categorical matching comparable to the other observers, so the drift and the categorical bounding can dissociate.

Finally, the lightness and chroma of the matches were examined against those of the test color, to see whether the saturation shift of Experiment 1 appears when the observer builds the color from a gray. Two biases differed from Experiment 1. Matches to dark test colors were lighter than the test color and matches to light test colors darker, so that lightness regressed toward the middle of the range (Figure 9d), and chroma showed no overall increase: it increased for less saturated colors and decreased for more saturated colors, as the null predicts (Figure 9e). Thus, the categorical structure of memory generalized from physical chips to CRT matching, whereas the saturation shift observed in Experiment 1 did not.

## 5. Experiment 3: memory for three colors

### 5.1 Methods

Experiment 3 tested recognition with the memory load increased to three colors (Figure 10a). Stimuli were the 406 OSA colors reproducible on the CRT of Experiment 2. For each observer, 32 test colors were selected from their own categories: the focal color and three border colors, lying at the boundary of the category, from each of the eight chromatic categories (red, orange, yellow, green, blue, purple, pink, and brown). Two observers (O5 and O10) participated in this experiment.

**Figure 10.**
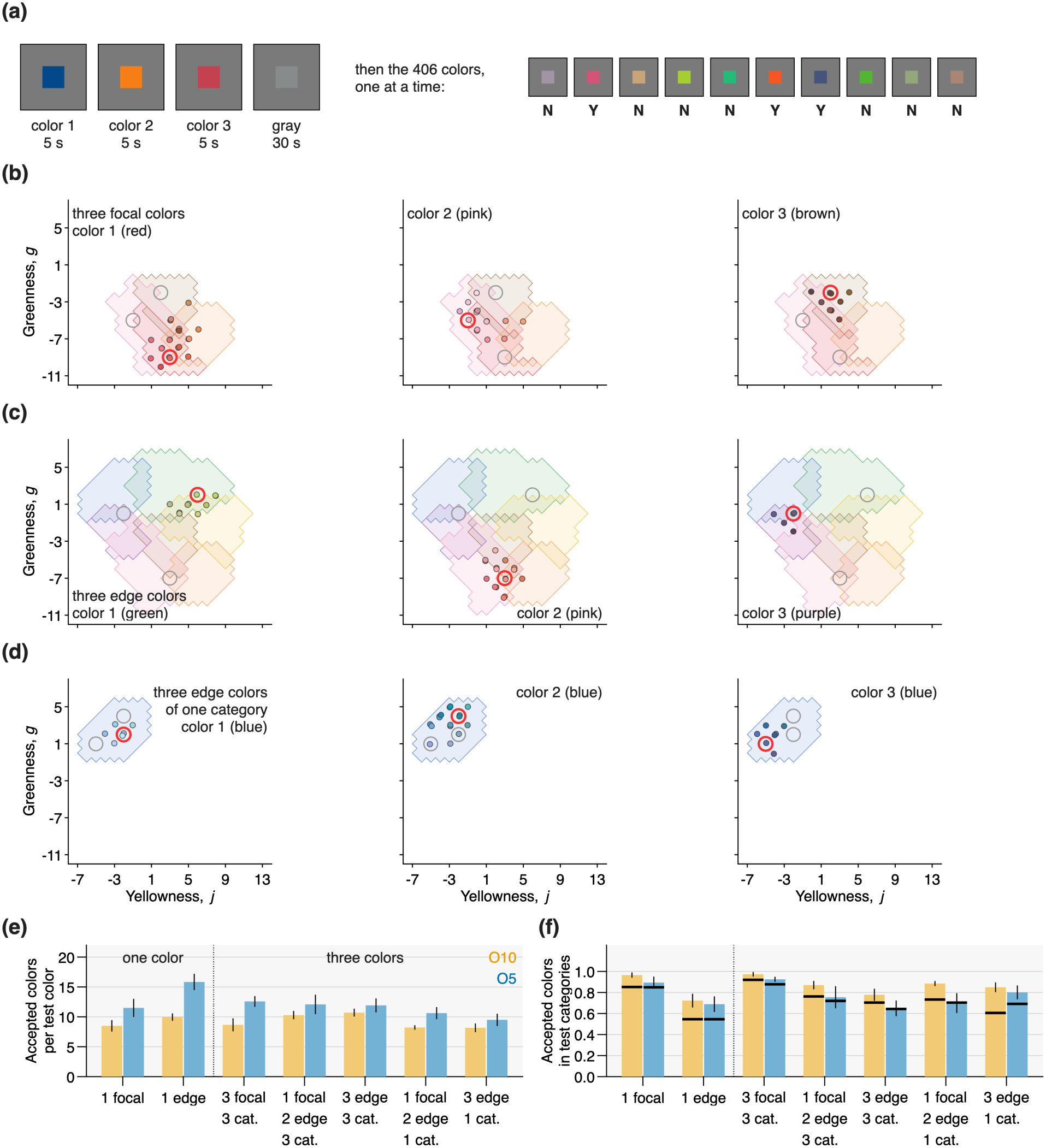
Memory for three colors (Experiment 3). (a) Trial procedure: three colors for 5 s each, 30 s of gray, then each of 406 colors accepted (Y) or rejected (N); in the control condition one color was remembered. (b–d) Three example trials for O10, one trial per row and one panel per remembered color: the panel’s test color (red ring), the other two test colors of the trial (gray rings), and the accepted colors that lay nearest to the panel’s test color (discs in their own color), over the observer’s category regions. (e) Number of accepted colors per remembered color, for one remembered color and the five kinds of triplet ("edge": border color; "3 cat." and "1 cat.": colors of three categories or of one), O10 (orange) and O5 (blue), with standard errors. (f) Proportion of accepted colors belonging to the test colors’ categories, for the same conditions; black bars, the null model.

On each trial, three test colors were presented for 5 s each, followed by 30 s of gray. The 406 colors were then presented individually in random order, and observers judged whether each could be one of the three remembered colors. Five kinds of triplet were used: three focal colors of three different categories; one focal and two border colors of three different categories; three border colors of three different categories; one focal and two border colors of one category; and three border colors of one category. Each kind was tested in 8 trials, except the fourth, which O10 completed 24 times (56 trials in all for O10, 40 for O5). In a control condition, each of the 32 test colors was remembered alone (8 focal and 24 border colors). The proportion of accepted colors belonging to the test colors’ categories was compared with the null model.

### 5.2 Results

Experiment 3 asked whether the categories still organize memory when three colors are held at once, a load near the capacity of color working memory, and whether a border color then still settles into one category. Figure 10b–d shows three trials: the accepted colors clustered within the categories of the remembered colors, even when the test colors lay at category boundaries. Before comparing conditions we checked that the heavier load had not simply loosened the criterion: the number of accepted colors per remembered color did not increase with the load (O10: 9.6 with one color and 8.9 with three; O5: 14.8 and 11.3; Figure 10e).

The measure is the proportion of accepted colors that belonged to the categories of the remembered colors, against the null model (Figure 10f; paired *t* tests over trials). With a single remembered color, the categorical effect of Experiment 1 was reproduced in a recognition task. For border colors the proportion exceeded the null for both observers (O10: 0.72 versus 0.55, *t*(23) = 3.6, *p* = 0.001; O5: 0.69 versus 0.55, *t*(23) = 2.7, *p* = 0.01); for focal colors, where the null is already high, it did so for O10 (0.97 versus 0.85, *t*(7) = 2.6, *p* = 0.03) but not reliably for O5 (0.89 versus 0.85, *t*(7) = 1.4, *p* = 0.21). With three remembered colors, O10 remained above the null for every kind of triplet (*t*(7) ≥ 2.5, *p* ≤ 0.04; for a focal and two border colors of one category, *t*(23) = 6.1, *p* < 10^-5^). O5 did not (all *p* ≥ 0.07); the largest difference was for three border colors of one category (0.80 versus 0.69, *t*(7) = 1.9, *p* = 0.10). When the three colors belonged to different categories, the categories together occupied a large fraction of the color space, producing a high null expectation and limiting sensitivity to a categorical effect. Thus, categorical structure remained evident for one observer when three colors were held in memory, and for the other only as a trend, and the effect was less measurable when the remembered colors spanned several categories.

## 6. General discussion

Three tasks addressed the questions of Figure 1. Colors mistaken for a remembered color were not simply the nearest colors in a uniform color space. They tended to belong to the same basic color category and to shift toward its focal color, beyond predictions from perceptual distance, lattice geometry, and category size. This extends previous evidence from hue lines and circles (Uchikawa & Shinoda, 1996; Bae et al., 2015; Hardman et al., 2017; Panichello et al., 2019; Sun et al., 2024) and from a single category (Boynton, Fargo, et al., 1989) to a three-dimensional color space sampled with physical colors.

The categorical structure was already present at the first, coarsest stage of selection, where the observer rejected only the chips that were clearly different and the gap between the observed purity and the null was widest; the later stages then narrowed the set within that category, mainly by distance from the test chip. Thus, category appears to define the region in which a remembered color is sought, while finer choices within that region depend mainly on perceptual distance.

This is consistent with models in which color memory combines categorical and continuous information (Bae et al., 2015; Persaud & Hemmer, 2016) or a coarse categorical representation preserves a finer representation that decays (Hardman et al., 2017; Panichello et al., 2019). Our cascade task makes these two components visible within the same trial: observers first selected by category and then by position within it.

Colors at category boundaries provide the clearest distinction from simple blurring. Rather than spreading across both sides of a boundary, remembered colors tended to fall within one category, although the category could change across occasions. This behavior is captured by the bowl-and-ball model we propose, in which categories act as bowls into which remembered colors settle (Figure 1b). Related attractor models have since been proposed for color working memory (Panichello et al., 2019; Chunharas, Rademaker, Brady, & Serences, 2022).

The systematic shift toward focal colors is consistent with this account. The attraction varied across observers—it was absent in one observer in Experiment 2—but the categorical constraint itself was robust. Experiment 3 suggests that the same structure can operate when several colors are remembered simultaneously, although its small sample and coarse measure make this conclusion tentative.

In Experiment 1, remembered colors became more saturated, consistent with previous reports (Newhall et al., 1957; Bartleson, 1960). This may partly follow from attraction toward focal colors, which tend to be relatively saturated. The effect was not reproduced on the CRT: chroma and lightness instead tended to regress toward the middle of the available range. This difference may reflect the task. In the cascade procedure, observers selected among simultaneously available physical samples, whereas in the CRT task they constructed a match starting from gray. Such regression toward central values is well documented in color memory and can arise when noisy memories are combined with a prior centered on the stimulus distribution (Huttenlocher, Hedges, & Vevea, 2000; Allred & Flombaum, 2014; Olkkonen & Allred, 2014; Olkkonen, Saarela, & Allred, 2016).

Verbal suppression reduced memory precision but did not remove its categorical structure. Conversely, selecting colors from a verbal description alone produced category purity, focal shifts, and saturation shifts similar to those of selection from memory, apart from a slightly smaller saturation shift for the final choice. Thus, memory and color names can produce similar categorical structure, but access to a name during encoding is not necessary for that structure to emerge.

This result does not resolve whether color categories originate primarily from language or vision. Language can influence color memory and discrimination (Lucy & Shweder, 1979; Roberson et al., 2000; Thierry, Athanasopoulos, Wiggett, Dering, & Kuipers, 2009; Forder & Lupyan, 2019; Souza et al., 2021), but categorical effects can also survive verbal interference (Pilling et al., 2003). Our results show that categorical structure is present in color memory even when verbal rehearsal is disrupted.

Several limitations should be noted. The stimulus gamut did not include saturated reds, white, or black, and the CRT could not reproduce highly saturated yellows. We used homogeneous color patches, whereas familiar objects in natural scenes may yield more precise color memory and smaller categorical shifts. Color constancy, for example, is nearly perfect when assessed using familiar objects in real scenes (Gegenfurtner, Weiss, & Bloj, 2024). Our conservative category definition left 11–17% of colors near category boundaries unclassified, although assigning these colors based on their most recent naming responses had little effect on the main results. Finally, our null model accounts for the observed magnitude of memory uncertainty and tests whether memory errors are categorically biased. It does not address whether color categories themselves influence the magnitude of memory uncertainty (Bae et al., 2014; Pratte et al., 2017; Taylor & Bays, 2018).

## 7. Conclusion

Across three tasks, remembered colors were organized by basic color categories rather than perceptual distance alone. They tended to remain within their category and shift toward its focal color, with categorical structure strongly emerging at the earliest, coarsest stage of selection. Verbal suppression did not remove this structure. A color in memory therefore behaves less like a point blurred uniformly by noise than like a ball in a bowl: it tends to settle toward the center of its category and, when placed near a boundary, to fall to one side or the other.

## Acknowledgments

We thank Kenji Yokoi for assistance with the data analysis. Preliminary reports of parts of the data were presented at conferences (Uchikawa, 1992, 1993; Uchikawa & Sugiyama, 1993; Uchikawa, Ujike, & Sugiyama, 1997); the data have not been published in a journal. The experiments and the bowl-and-ball model were also introduced, in outline, in a recent review of the laboratory’s work (Morimoto et al., 2026). For the purpose of open access, the author has applied a CC BY public copyright license to any Author Accepted Manuscript version arising from this submission.

## CRediT authorship contribution statement

**Takuma Morimoto:** Data curation, Formal analysis, Funding acquisition, Software, Visualization, Writing – original draft, Writing – review & editing. **Hideki Maruyama:** Investigation, Methodology, Writing – review & editing. **Tohru Sugiyama:** Investigation, Methodology, Software, Writing – review & editing. **Keiji Uchikawa:** Conceptualization, Methodology, Resources, Supervision, Writing – review & editing.

## References

Allred, S. R., & Flombaum, J. I. (2014). Relating color working memory and color perception. Trends in Cognitive Sciences, 18(11), 562–565.

Bae, G. Y., Olkkonen, M., Allred, S. R., & Flombaum, J. I. (2015). Why some colors appear more memorable than others: A model combining categories and particulars in color working memory. Journal of Experimental Psychology: General, 144(4), 744–763.

Bae, G. Y., Olkkonen, M., Allred, S. R., Wilson, C., & Flombaum, J. I. (2014). Stimulus-specific variability in color working memory with delayed estimation. Journal of Vision, 14(4):7, 1– 23.

Bartleson, C. J. (1960). Memory colors of familiar objects. Journal of the Optical Society of America, 50(1), 73–77.

Bartleson, C. J. (1961). Color in memory in relation to photographic reproduction. Photographic Science and Engineering, 5, 327–331.

Berlin, B., & Kay, P. (1969). Basic color terms: Their universality and evolution. Berkeley: University of California Press.

Bodrogi, P., & Tarczali, T. (2001). Colour memory for various sky, skin, and plant colours: Effect of the image context. Color Research and Application, 26(4), 278–289.

Bornstein, M. H. (1976). Name codes and color memory. American Journal of Psychology, 89(2), 269–279.

Bornstein, M. H., & Korda, N. O. (1984). Discrimination and matching within and between hues measured by reaction times: Some implications for categorical perception and levels of information processing. Psychological Research, 46(3), 207–222.

Boynton, R. M., Fargo, L., Olson, C. X., & Smallman, H. S. (1989). Category effects in color memory. Color Research and Application, 14(5), 229–234.

Boynton, R. M., MacLaury, R. E., & Uchikawa, K. (1989). Centroids of color categories compared by two methods. Color Research and Application, 14(1), 6–15.

Boynton, R. M., & Olson, C. X. (1987). Locating basic colors in the OSA space. Color Research and Application, 12(2), 94–105.

Boynton, R. M., & Olson, C. X. (1990). Salience of chromatic basic color terms confirmed by three measures. Vision Research, 30(9), 1311–1317.

Burnham, R. W., & Clark, J. R. (1954). A color memory test. Journal of the Optical Society of America, 44(8), 658–659.

Burnham, R. W., & Clark, J. R. (1955). A test of hue memory. Journal of Applied Psychology, 39(3), 164–172.

Chunharas, C., Rademaker, R. L., Brady, T. F., & Serences, J. T. (2022). An adaptive perspective on visual working memory distortions. Journal of Experimental Psychology: General, 151(10), 2300–2323.

Davidoff, J., Davies, I., & Roberson, D. (1999). Colour categories in a stone-age tribe. Nature, 398(6724), 203–204.

de Vries, J. P., Akbarinia, A., Flachot, A., & Gegenfurtner, K. R. (2022). Emergent color categorization in a neural network trained for object recognition. eLife, 11, e76472.

Donkin, C., Nosofsky, R., Gold, J., & Shiffrin, R. (2015). Verbal labeling, gradual decay, and sudden death in visual short-term memory. Psychonomic Bulletin & Review, 22(1), 170– 178.

Forder, L., & Lupyan, G. (2019). Hearing words changes color perception: Facilitation of color discrimination by verbal and visual cues. Journal of Experimental Psychology: General, 148(7), 1105–1123.

Franklin, A., & Davies, I. R. L. (2004). New evidence for infant colour categories. British Journal of Developmental Psychology, 22(3), 349–377.

Garside, D. J., Chang, A. L. Y., Selwyn, H. M., & Conway, B. R. (2025). The origin of color categories. Proceedings of the National Academy of Sciences, 122(1), e2400273121.

Gegenfurtner, K. R., Weiss, D., & Bloj, M. (2024). Color constancy in real-world settings. Journal of Vision, 24(2), 12. 10.1167/jov.24.2.12

Hamwi, V., & Landis, C. (1955). Memory for color. Journal of Psychology, 39, 183–194.

Hanawalt, N. G., & Post, B. E. (1942). Memory trace for color. Journal of Experimental Psychology, 30(3), 216–227.

Hansen, T., Olkkonen, M., Walter, S., & Gegenfurtner, K. R. (2006). Memory modulates color appearance. Nature Neuroscience, 9(11), 1367–1368.

Hardman, K. O., Vergauwe, E., & Ricker, T. J. (2017). Categorical working memory representations are used in delayed estimation of continuous colors. Journal of Experimental Psychology: Human Perception and Performance, 43(1), 30–54.

Harnad, S. (Ed.). (1987). Categorical perception: The groundwork of cognition. Cambridge: Cambridge University Press.

Hasantash, M., & Afraz, A. (2020). Richer color vocabulary is associated with better color memory but not color perception. Proceedings of the National Academy of Sciences, 117(49), 31046–31052.

Hasantash, M., Lafer-Sousa, R., Afraz, A., & Conway, B. R. (2019). Paradoxical impact of memory on color appearance of faces. Nature Communications, 10, 3010.

Heider, E. R. (1972). Universals in color naming and memory. Journal of Experimental Psychology, 93(1), 10–20.

Heider, E. R., & Olivier, D. C. (1972). The structure of the color space in naming and memory for two languages. Cognitive Psychology, 3(2), 337–354.

Hering, E. (1964). Outlines of a theory of the light sense (L. M. Hurvich & D. Jameson, Trans.). Cambridge, MA: Harvard University Press. (Original work published 1920.)

Huttenlocher, J., Hedges, L. V., & Vevea, J. L. (2000). Why do categories affect stimulus judgment? Journal of Experimental Psychology: General, 129(2), 220–241.

Ishihara, S. (1997). Ishihara’s tests for colour deficiency (38 plates ed.). Kanehara & Co.

Jin, E. W., & Shevell, S. K. (1996). Color memory and color constancy. Journal of the Optical Society of America A, 13(10), 1981–1991.

Kay, P., & Kempton, W. (1984). What is the Sapir-Whorf hypothesis? American Anthropologist, 86(1), 65–79.

Kay, P., & McDaniel, C. K. (1978). The linguistic significance of the meanings of basic color terms. Language, 54(3), 610–646.

Kuriki, I., Lange, R., Muto, Y., Brown, A. M., Fukuda, K., Tokunaga, R., Lindsey, D. T., Uchikawa, K., & Shioiri, S. (2017). The modern Japanese color lexicon. Journal of Vision, 17(3):1, 1–18.

Lin, H., Luo, M. R., MacDonald, L. W., & Tarrant, A. W. S. (2001). A cross-cultural colour-naming study. Part I: Using an unconstrained method. Color Research and Application, 26(1), 40–60.

Lindsey, D. T., & Brown, A. M. (2006). Universality of color names. Proceedings of the National Academy of Sciences, 103(44), 16608–16613.

Ling, Y., & Hurlbert, A. (2008). Role of color memory in successive color constancy. Journal of the Optical Society of America A, 25(6), 1215–1226.

Lucy, J. A., & Shweder, R. A. (1979). Whorf and his critics: Linguistic and nonlinguistic influences on color memory. American Anthropologist, 81(3), 581–615.

MacAdam, D. L. (1974). Uniform color scales. Journal of the Optical Society of America, 64(12), 1691–1702.

MacAdam, D. L. (1978). Colorimetric data for samples of OSA uniform color scales. Journal of the Optical Society of America, 68(1), 121–130.

Magnussen, S. (2000). Low-level memory processes in vision. Trends in Neurosciences, 23(6), 247–251.

Morimoto, T., Kuriki, I., Shinomori, K., Yoshizawa, T., Amano, K., Koida, K., & Uchikawa, K. (2026). The Verriest Lecture: A psychophysical journey from sensory signals to the many facets of color perception. Journal of the Optical Society of America A, submitted.

Nemes, V. A., Parry, N. R. A., Whitaker, D., & McKeefry, D. J. (2012). The retention and disruption of color information in human short-term visual memory. Journal of Vision, 12(1):26, 1–14.

Newhall, S. M., Burnham, R. W., & Clark, J. R. (1957). Comparison of successive with simultaneous color matching. Journal of the Optical Society of America, 47(1), 43–56.

Nickerson, D. (1981). OSA uniform color scale samples: A unique set. Color Research and Application, 6(1), 7–33.

Nilsson, T. H., & Nelson, T. M. (1981). Delayed monochromatic hue matches indicate characteristics of visual memory. Journal of Experimental Psychology: Human Perception and Performance, 7(1), 141–150.

Olkkonen, M., & Allred, S. R. (2014). Short-term memory affects color perception in context. PLoS ONE, 9(1), e86488.

Olkkonen, M., Hansen, T., & Gegenfurtner, K. R. (2008). Color appearance of familiar objects: Effects of object shape, texture, and illumination changes. Journal of Vision, 8(5):13, 1– 16.

Olkkonen, M., Saarela, T. P., & Allred, S. R. (2016). Perception-memory interactions reveal a computational strategy for perceptual constancy. Journal of Vision, 16(3):38, 1–21.

Overkott, C., & Souza, A. S. (2022). Verbal descriptions improve visual working memory but have limited impact on visual long-term memory. Journal of Experimental Psychology: General, 151(2), 321–347.

Panichello, M. F., DePasquale, B., Pillow, J. W., & Buschman, T. J. (2019). Error-correcting dynamics in visual working memory. Nature Communications, 10, 3366.

Pérez-Carpinell, J., Baldoví, R., de Fez, M. D., & Castro, J. (1998). Color memory matching: Time effect and other factors. Color Research and Application, 23(4), 234–247.

Persaud, K., & Hemmer, P. (2016). The dynamics of fidelity over the time course of long-term memory. Cognitive Psychology, 88, 1–21.

Pilling, M., Wiggett, A., Özgen, E., & Davies, I. R. L. (2003). Is color "categorical perception" really perceptual? Memory & Cognition, 31(4), 538–551.

Pratte, M. S., Park, Y. E., Rademaker, R. L., & Tong, F. (2017). Accounting for stimulus-specific variation in precision reveals a discrete capacity limit in visual working memory. Journal of Experimental Psychology: Human Perception and Performance, 43(1), 6–17.

Regier, T., & Kay, P. (2009). Language, thought, and color: Whorf was half right. Trends in Cognitive Sciences, 13(10), 439–446.

Regier, T., Kay, P., & Cook, R. S. (2005). Focal colors are universal after all. Proceedings of the National Academy of Sciences, 102(23), 8386–8391.

Roberson, D., Davidoff, J., Davies, I. R. L., & Shapiro, L. R. (2005). Color categories: Evidence for the cultural relativity hypothesis. Cognitive Psychology, 50(4), 378–411.

Roberson, D., Davies, I., & Davidoff, J. (2000). Color categories are not universal: Replications and new evidence from a stone-age culture. Journal of Experimental Psychology: General, 129(3), 369–398.

Siple, P., & Springer, R. M. (1983). Memory and preference for the colors of objects. Perception & Psychophysics, 34(4), 363–370.

Skelton, A. E., Catchpole, G., Abbott, J. T., Bosten, J. M., & Franklin, A. (2017). Biological origins of color categorization. Proceedings of the National Academy of Sciences, 114(21), 5545–5550.

Souza, A. S., Overkott, C., & Matyja, M. (2021). Categorical distinctiveness constrains the labeling benefit in visual working memory. Journal of Memory and Language, 119, 104242.

Souza, A. S., & Skóra, Z. (2017). The interplay of language and visual perception in working memory. Cognition, 166, 277–297.

Sturges, J., & Whitfield, T. W. A. (1995). Locating basic colours in the Munsell space. Color Research and Application, 20(6), 364–376.

Sun, M., Yang, X., & Wang, C. (2024). Color category and inter-item interaction influence color working memory codependently. Journal of Vision, 24(9):5.

Taylor, R., & Bays, P. M. (2018). Efficient coding in visual working memory accounts for stimulus-specific variations in recall. Journal of Neuroscience, 38(32), 7132–7142.

Thierry, G., Athanasopoulos, P., Wiggett, A., Dering, B., & Kuipers, J.-R. (2009). Unconscious effects of language-specific terminology on preattentive color perception. Proceedings of the National Academy of Sciences, 106(11), 4567–4570.

Uchikawa, H., Uchikawa, K., & Boynton, R. M. (1989). Influence of achromatic surrounds on categorical perception of surface colors. Vision Research, 29(7), 881–890.

Uchikawa, K. (1983). Purity discrimination: Successive vs simultaneous comparison method. Vision Research, 23(1), 53–58.

Uchikawa, K. (1992). Categorical characteristics of color discrimination in memory. In Advances in Color Vision, Technical Digest Series (Vol. 4, pp. 192–194, paper SaC1). Optical Society of America.

Uchikawa, K. (1993). Categorical nature of color memory. In OSA Annual Meeting, Technical Digest Series (Vol. 16, p. 112, paper WJ.5). Optical Society of America.

Uchikawa, K., & Boynton, R. M. (1987). Categorical color perception of Japanese observers: Comparison with that of Americans. Vision Research, 27(10), 1825–1833.

Uchikawa, K., & Ikeda, M. (1981). Temporal deterioration of wavelength discrimination with successive comparison method. Vision Research, 21(4), 591–595.

Uchikawa, K., & Ikeda, M. (1986). Accuracy of memory for brightness of colored lights measured with successive comparison method. Journal of the Optical Society of America A, 3(1), 34–39.

Uchikawa, K., Kuriki, I., & Shinoda, H. (1993). Categorical color-name regions of a color space in aperture and surface color modes. Journal of the Illuminating Engineering Institute of Japan, 77(6), 346–354 (in Japanese).

Uchikawa, K., Kuriki, I., & Tone, Y. (1998). Measurement of color constancy by color memory matching. Optical Review, 5(1), 59–63.

Uchikawa, K., & Shinoda, H. (1996). Influence of basic color categories on color memory discrimination. Color Research and Application, 21(6), 430–439.

Uchikawa, K., & Sugiyama, T. (1993). Effects of eleven basic color categories on color memory. Investigative Ophthalmology & Visual Science, 34(4), 745 (ARVO abstract).

Uchikawa, K., Ujike, H., & Sugiyama, T. (1997). Categorical characteristics of multiple-color memory. In C. Dickinson, I. Murray, & D. Carden (Eds.), John Dalton’s colour vision legacy (pp. 409–414). Taylor & Francis.

Wilschut, T., & Mathôt, S. (2022). Interactions between visual working memory, attention, and color categories: A pupillometry study. Journal of Cognition, 5(1), 16.

Witzel, C. (2019). Misconceptions about colour categories. Review of Philosophy and Psychology, 10(3), 499–540.

Witzel, C., & Gegenfurtner, K. R. (2013). Categorical sensitivity to color differences. Journal of Vision, 13(7):1, 1–33.

Witzel, C., & Gegenfurtner, K. R. (2015). Categorical facilitation with equally discriminable colors. Journal of Vision, 15(8):22, 1–33.

Witzel, C., & Gegenfurtner, K. R. (2018). Color perception: Objects, constancy, and categories. Annual Review of Vision Science, 4, 475–499.

Witzel, C., Valkova, H., Hansen, T., & Gegenfurtner, K. R. (2011). Object knowledge modulates colour appearance. i-Perception, 2(1), 13–49.

Yendrikhovskij, S. N., Blommaert, F. J. J., & de Ridder, H. (1999). Color reproduction and the naturalness constraint. Color Research and Application, 24(1), 52–67.

Zaslavsky, N., Kemp, C., Regier, T., & Tishby, N. (2018). Efficient compression in color naming and its evolution. Proceedings of the National Academy of Sciences, 115(31), 7937–7942.

